# Estradiol treatment after ovariectomy differently affects middle-aged lean and diet-induced obese rats and mice

**DOI:** 10.64898/2026.11.27.769763

**Authors:** Lucie D Desmoulins, Matthieu J Maroteaux, Courtney M Dugas, Alice B Walker, Sophie Kamenetsky, Alyssa F DeLarge, Roslyn K Davis, Janet B Ruscher, Jill M Daniel, Zsombok Andrea

## Abstract

**Background:** Decreased levels of estrogens associated with menopause have been linked to significant weight gain in women, increasing their risk of developing metabolic disorders including obesity, insulin resistance and diabetes mellitus. Recent studies suggest that hormone therapy could help prevent weight gain and improve insulin sensitivity; however, data from clinical trials including women with a range of health conditions show conflicting results. In this study, the aim was to determine whether diet-induced metabolic disorders prior to loss of estrogens could reduce the beneficial effects of hormone therapy on the metabolic outcomes.

**Methods:** Nine-month-old female C57BL/6J mice and Long-Evans rats were fed with either a high-fat diet (HFD) or a control diet (LFD) for 12 weeks before being ovariectomized (OVX) and receiving 17β-estradiol (E2) or vehicle via a subcutaneous silastic implant. After 8 weeks of E2 treatment, the metabolic phenotype was evaluated before collecting the liver and blood samples for further molecular analyses.

**Results:** E2 treatment prevented OVX-induced weight gain and hyperglycemia in LFD-fed animals and decreased body weight, blood glucose and insulin levels in HFD-fed animals. In rats, E2 treatment decreased glucose-stimulated insulin secretion, increased the hepatic expression of insulin receptor beta (IRβ) in lean rats, and increased the insulin dependent glucose transporter GLUT2, regardless of the diet. In mice, E2 decreased insulin-stimulated glucose uptake and increased the expression of the non-insulin dependent glucose transporter GLUT1 in the liver, regardless of the diet. Species differences and the overall effect of E2 were further evaluated following an established method for within-paper meta-analyses.

**Conclusion:** E2 treatment had beneficial effects in lean and obese animals regarding body composition and metabolic status. Our findings suggest that, in rats, estradiol treatment modulates hepatic insulin clearance and/or hepatic insulin sensitivity; whereas in mice, E2 modulates non-insulin mediated hepatic glucose uptake without improving insulin sensitivity. Although these differential mechanisms may be species dependent, we found that mice were significantly more affected by HFD compared to rats; therefore, different stages of metabolic dysfunctions may play a role.

**Plain English summary:** Many women gain weight and develop health problems such as obesity, insulin resistance, and diabetes after menopause, when estrogens levels naturally decline. Hormone therapy has been proposed to reduce these risks, but studies in women have shown mixed results. This study investigated whether obesity and metabolic dysfunctions before the loss of estrogens influence the benefits of hormonal treatment. Middle-aged female mice and rats were fed either a low-fat diet or a high-fat diet for 12 weeks before complete removal of the ovaries, to mimic menopause. Hormonal treatment (estradiol) or placebo was delivered via a subcutaneous implant for an additional eight weeks. The results showed that hormone treatment improved the metabolic health of both lean and obese animals. In lean animals, estradiol prevented menopause-related weight gain and high blood sugar levels. In obese animals, estradiol reduced body weight, blood glucose and insulin levels. However, the way estradiol produced these benefits differed between the two species. In rats, estradiol appeared to affect how the liver clears insulin from the bloodstream. In mice, estradiol increased the liver’s ability to remove glucose from the bloodstream through pathways that do not depend on insulin. These findings suggest that hormonal therapy can improve metabolic health even when obesity is already present before menopause. However, the biological mechanisms may differ depending on the severity of the metabolic dysfunctions and the species studied, highlighting the complexity of hormone therapy’s effects on metabolism. Further research is needed to understand how these findings apply to women.

**Highlights:**

- Mice developed a more severe metabolic condition following HFD and OVX compared to rats.
- E2 treatment had beneficial impact on the metabolic phenotype of mice and rats after ovariectomy, regardless of the diet consumed.
- E2 treatment decreased glucose-stimulated insulin secretion in rats and stimulated the hepatic expression of insulin receptor beta (IRβ) and insulin dependent glucose transporter GLUT2, suggesting an increased hepatic insulin clearance and/or hepatic insulin sensitivity.
- E2 treatment decreased insulin-stimulated glucose uptake in mice and increased non-insulin dependent glucose transporter GLUT1 expression in the liver, suggesting an increase in non-insulin mediated hepatic glucose uptake.

## Introduction

The loss of circulating ovarian hormones due to menopause impacts multiple organ systems and is associated with increased risks of cognitive decline and neurodegenerative disorders (1). Preclinical studies, mainly conducted in rats and mice, show that estradiol treatment is neuroprotective and can support cognitive functions in the long term (2, 3); however, clinical studies indicate that postmenopausal women respond differently to hormone therapy and the outcomes are inconsistent. Furthermore, analysis of data from the Women’s Health Initiative Memory Study (WHIMS) by Espeland and colleagues revealed an increased risk of dementia and cognitive impairment following hormone therapy in women with diabetes mellitus compared to women without diabetes (4). These data suggest that pre-existing metabolic conditions may be responsible for the lack of beneficial effects of hormone therapy on cognitive functions.

Estradiol plays a critical role in the regulation of a variety of physiological functions, including energy metabolism. Sex differences in metabolic phenotype and protection from obesity-related metabolic and cardiovascular complications before menopause are recognized in both animal models and clinical subjects (5, 6, 7). In mice, high-fat diet (HFD) feeding increases body mass and adiposity in both sexes leading to mild hyperglycemia with less marked hyperinsulinemia in females, insulin resistance, and glucose intolerance (8). These sex differences are not observed when females are ovariectomized (9) suggesting that circulating ovarian hormones have an important role in the maintenance of normal glucose homeostasis. Indeed, loss of estrogens accompanying menopause has been associated with the development of obesity and metabolic disorders (10, 11). In general, OVX alone causes a significant increase of body weight in female C57BL/6J mice, whereas treatment with 17-β estradiol (E2) or a selective estrogen receptor (ER) modulator prevents body weight increase, visceral adipose tissue accumulation, and adipocyte hypertrophy and reduces serum leptin levels. Hormone treatment also improves hepatic and muscle lipid homeostasis, increases energy expenditure, lowers fed and fasting glucose and insulin levels, and improves glucose and insulin tolerance (12). Similarly to these pre-clinical findings, data from clinical trials suggest that menopausal hormone therapy in women without diabetes is associated with a reduction in fasting glucose and insulin levels, improved insulin sensitivity, and reduction of new-onset type 2 diabetes mellitus (13, 14, 15, 16, 17). On the other hand, some of the clinical studies suggest that estradiol supplementation is not always beneficial in post-menopausal women and is influenced by the pre-existence of health conditions (18, 19, 20, 21).

Although pre-clinical studies have demonstrated that estradiol treatment prevented the development of metabolic dysfunctions, it is important to note that most of these investigations using ovariectomy as a model of menopause were performed in young animals and hormone therapy was often started simultaneously with a high-fat diet feeding (9, 10, 22, 23). Due to the experimental design of these studies the effects of hormone treatment were observed in healthy subjects or at the same time as the onset of metabolic disorders and thereby demonstrate the effect of hormone therapy on the onset of menopause-associated metabolic changes. Here, we aimed to determine whether pre-existing metabolic disorders at middle age influence the beneficial effects of hormone therapy on metabolic outcomes. Rats and mice are animal models commonly used for studying aging, cognitive functions and metabolic disorders. Each species has different advantages and can provide complementary data; therefore, both rats and mice were used in our study. Our findings evaluate the consequences of HFD, OVX and E2 treatment on the metabolic phenotype in both animal models. In addition, a mini meta-analysis evaluating the overall impact of diet and hormone treatment across species supports the findings. Overall, our data demonstrates that the consumed diet (hypercaloric HFD vs. control LFD) determines the impact of OVX on energy metabolism. Estradiol treatment is beneficial for the proper maintenance of energy homeostasis in both HFD- and LFD-fed animals; however, the impact of E2 treatment is more moderate in HFD-fed subjects.

## Materials and methods

### Animals

Female C57Bl/6J mice (Jackson Laboratory) and Long-Evans rats (Envigo) were purchased at the age of 10 weeks. The animals were pair-housed in rooms maintained at 20±1°C on a 12-hour light/12-hour dark cycle, with *ad libitum* access to food and water except when specified. Experiments were conducted based on the guidelines of the National Institutes of Health Guide for the Care and Use of Laboratory Animals and approved by Tulane University’s Institutional Animal Care and Use Committee.

### Experimental design

After one week of acclimatization in the animal facility, mice and rats were placed on a phytoestrogen-free control diet (low-fat diet or LFD, BioServ #F4031, 16% fat; 3.93kcal/g). At approximately 9.5 months of age, the animals were randomly divided into two groups and received a phytoestrogen-free high-fat diet (HFD, BioServ #F3282, 59% fat; 5.49kcal/g) or were kept on the LFD for the remainder of the study (Fig. 1A). After ∼12 weeks of HFD (12-13 months of age), LFD- and HFD-fed animals underwent bilateral ovariectomy (OVX) and were implanted with capsules delivering either 17-β estradiol (E2) or cholesterol (VEH). Metabolic assessments as detailed below were conducted after 12 weeks of HFD diet (12–13-month-old HFD-fed mice and rats (intact HFD group) and age-matched control animals (intact LFD group)), and after ∼8 weeks of treatment following OVX (HFD-E2, HFD-VEH, LFD-E2, and LFD-VEH groups).

**Figure 1:**
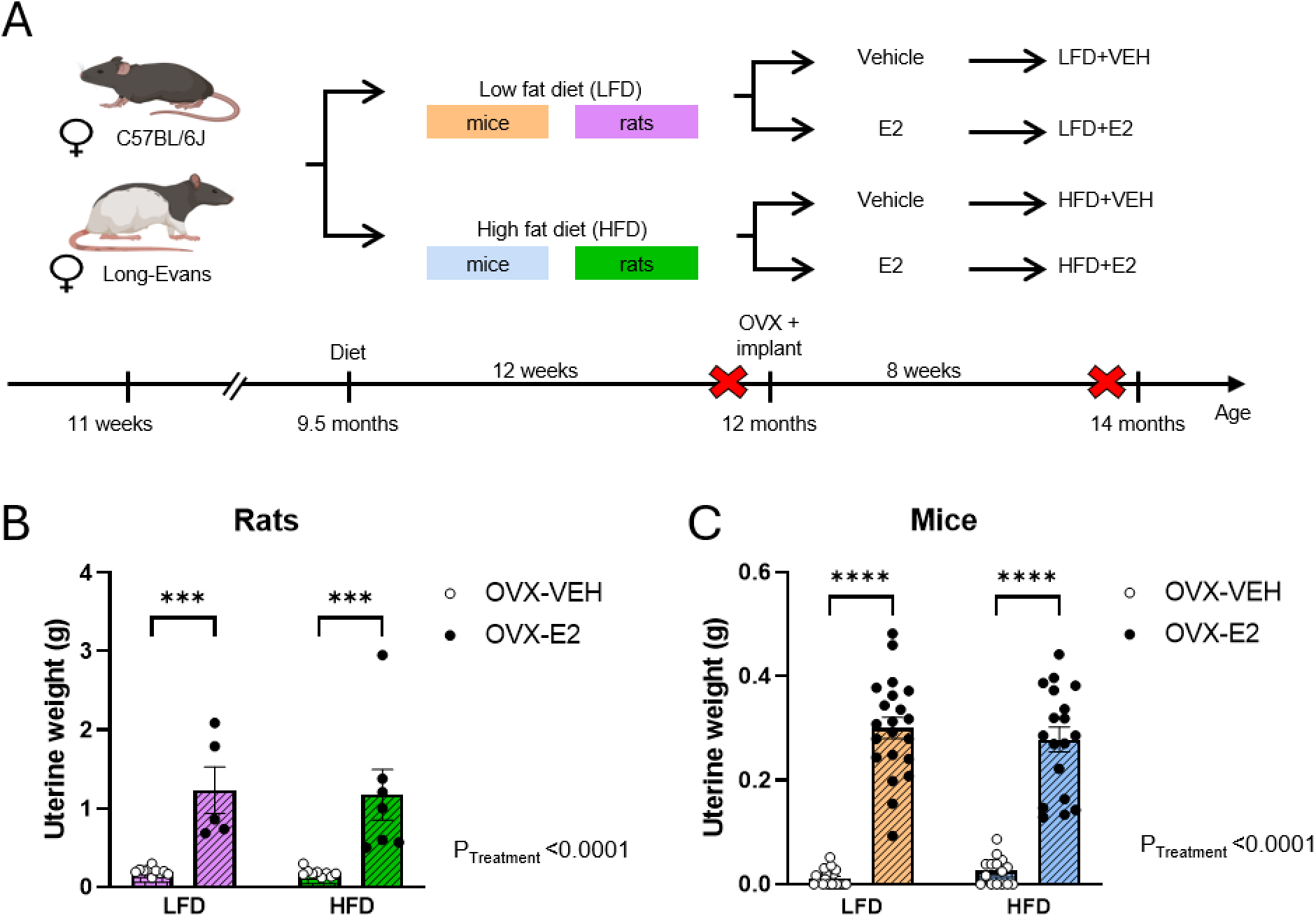
Experimental design. **(A)** Eleven weeks old female rats and mice were fed a low-fat diet (LFD) for ∼7 months. At approximately 9.5 months of age, animals were exposed to a high-fat diet (HFD) or kept on the LFD for ∼12 weeks, before undergoing bilateral ovariectomy (OVX) together with subcutaneous implantation of capsules delivering either 17-β estradiol (E2) or cholesterol (vehicle, VEH). Red crosses on the timeline represent metabolic testing, performed after ∼12 weeks of HFD feeding (before OVX) and after ∼20 weeks of HFD feeding and eight weeks of E2 or VEH treatment. After euthanasia, the uteri were dissected to confirm successful OVX and E2 treatment. Uterine weights were determined with a scale or by DXA in **(B)** n=6-10 rats per group, and in **(C)** n=15-22 mice per group. Data are represented as mean ± SEM. The effects of diet and treatment were analyzed by Two-way ANOVA followed by Uncorrected Fisher’s LSD multiple comparisons test (*** P<0.001; **** P<0.0001). Significant ANOVA result: (B) Treatment: F (1, 27) = 32.53; P<0.0001; (C): Treatment: F (1, 72) = 266.5; P<0.0001.

### Ovariectomy and hormone treatment

In mice, anesthesia was induced with isoflurane and Meloxicam (5 mg/kg, subcutaneous (SC)) was used as pain killer prior to the start of the surgery. In rats, anesthesia was induced by intra-peritoneal (IP) injection of ketamine (100 mg/kg) and xylazine (7 mg/kg) and Buprenorphine (0.375 mg/kg, SC) was used as pain killer. Bilateral ovariectomy was performed on all of the animals as described previously (24, 25, 26). Briefly, the incision areas were shaved on each side, then cleaned with alcohol and betadine solution. A 1-2-cm flank incision was performed at T12-L2 levels, and the ovary and surrounding fat were pulled out of the body cavity. A hemostat was placed at the boundary between the oviduct and uterus, and a non-absorbable suture was placed just below the hemostat, next to the uterus to prevent blood loss. The ovary was removed with scissors above the ligature, and the uterus was returned to the abdomen. The same process was repeated on the other side.

At the time of surgery, a 5 mm silastic capsule was implanted SC at the dorsal base of the neck to deliver the hormone treatment for the rest of the study. Capsule implants prepared for the rats contained 25% E2 in cholesterol whereas capsule implants prepared for the mice contained 2.5% E2 in cholesterol. Control animals were implanted with a capsule containing 100% cholesterol (VEH). The optimal concentration of E2 in the implants were determined in previous studies to maintain blood estradiol levels within physiological ranges (∼37 pg/ml in rats (27); ∼69 pg/ml in mice (25)). In this study, to confirm successful ovariectomies and validate estradiol administration, uteri were dissected at the time of sacrifice, and uterine weights were determined using a scale or by dual energy X-ray absorptiometry (DXA) (Fig. 1B-C).

All incisions were closed in two layers with interrupted polydioxanone absorbable sutures. The animals were placed in a clean cage on a heating pad and allowed to recover from anesthesia before being returned to the vivarium. All animals were pair-housed with a diet and treatment matched cage mate. To prevent scar tissue development, the implantation area was gently massaged weekly.

### Metabolic assessments

Body composition was determined by DXA (InAlyzer2, model M, Micro Photonics Inc., Allentown, PA, USA) using 80kV/1.20mA and 45kV/0.85mA in a fan beam configuration. DXA achieves a precision of less than 5% coefficient of variation (CV), with a standard deviation (SD) of less than 1%. The scan area was 14x21cm, with an image pixel pitch of 99x99μm. Calibration with a reference phantom was performed daily, as described by the manufacturer. Mice and rats were maintained under light anesthesia (isoflurane 2%) throughout the procedure.

Glucose tolerance tests (GTT) were performed following a 5-hour food restriction starting at 9:00 am in clean cages with free access to water. A solution of 20-30% D-glucose was injected IP (2g/kg of body weight or 2g/kg of lean mass, as specified in the text). Blood samples were collected using heparinized microhematocrit Capillary Tubes (#22-362566, Fisher Scientific) from a tail snip before (T0) and 15, 30, 60 and 120 minutes after glucose injection. Blood glucose levels were determined using a hand-held glucose meter (One Touch Verio Flex) and plasma insulin and C-peptide were measured by ELISA (Ultra-Sensitive Mouse Insulin ELISA Kit #90080; Ultra-Sensitive Rat Insulin ELISA Kit #90060; Rat C-Peptide ELISA Kit #90055, Crystal Chem).

Insulin tolerance tests (ITT) were performed following a 2-hour food restriction starting at 9:00 am in clean cages with free access to water. Insulin (Novolin R insulin) was injected IP (0.75 U/kg of body weight or 0.75 U/kg of lean mass, as specified in the text), and blood glucose levels were recorded as described above, before (T0) and 15, 30, 60 and 120 minutes after insulin injection.

Changes in glucose and insulin levels during the metabolic tests were determined using the area under the curve (AUC) calculated above (GTT) or below (ITT) T0 value (Prism 10, GraphPad). In addition, the slope representing the rate of changes in blood glucose between T0 and T15 following insulin injection was calculated as (glucose level at T15 – glucose level at T0)/15. Insulin sensitivity was assessed using the homeostasis model assessment of insulin resistance (HOMA-IR), calculated as (glucose level at T0 [mmol/l] x insulin level at T0 [μU/ml])/22.5. Please note that in rodents the HOMA-IR index is not an accurate measurement (28) and the observed differences in HOMA-IR are only used to evaluate relative changes between groups.

Indirect calorimetry measures were performed in mice using TSE Phenomaster metabolic chambers (TSE Systems). After 3 days of acclimatation, recordings were performed for 24h (light cycle 6:00 am to 6:00 pm and dark cycle 6:00 pm to 6:00 am) and data were collected every 10 min for analysis of gas exchange (O2 and CO2) and locomotor activity in the X-Y axes. Respiratory exchange rate (RER) and heat production were calculated according to the manufacturer’s guidelines (PhenoMaster Software, TSE System).

### Simple western

The collected tissue samples were snap frozen in liquid nitrogen, then homogenized in ice cold RIPA buffer (ThermoFisher) supplemented with 2 mM EDTA, phosphatase and protease inhibitors (Sigma) followed by sonication and centrifugation at 13,000 rpm for 20 min at 4° C. The supernatant was collected, and total protein was measured by Micro BCA assay (ThermoFisher). The Jess capillary western system (Protein Simple) was used according to manufacturer instructions. Briefly, 1 μg/μL of lysate was mixed with 5X fluorescent master mix and heated to 95°C for 5 min. The lysate mixture, total protein normalization reagent (DM-PN02), blocking reagent (antibody diluent 2), primary antibody, anti-rabbit HRP-conjugated secondary antibody (DM-001), chemiluminescent substrate and wash buffer were added to the designated wells in the 12-230 kDa Fluorescence Separation Module (SM-FL001). Insulin receptor-beta (Cell Signaling, #3025), GLUT-1 (Protein Tech, #21829-1-AP), and GLUT-2 (Protein Tech, #66889-1-Ig) were normalized to GAPDH or total protein. Compass software (Protein Simple) was used to analyze data.

### Droplet digital PCR

Droplet digital PCR (ddPCR) was used to determine gene expression of estrogen receptor alpha (Esr1). Total RNA was isolated using a Qiagen Mini-kit and RNA concentration was quantified using Nanodrop 2000 (Thermo Scientific). Reagents, primers (dMmuCPE5092741 and dRnoCPE5166290), and probes were purchased from Bio-Rad for the One-Step RT-ddPCR system. ddPCR was performed on the QX200 system (Bio-Rad) and cDNA concentration was determined with the QuantaSoft analysis software (Bio-Rad).

### Statistical analysis

Data are expressed as mean ± SEM. All statistical analyses were performed using Prism 11.0.0 (GraphPad), except for the analysis of covariance (ANCOVA) that was performed using SPSS Statistics (IBM). Outliers were identified using the ROUT method (Q=1%) and removed from analyses. The effect of diet before OVX was tested using unpaired t-test. The effects of diet and treatment were analyzed using two-way ANOVA followed by Uncorrected Fisher’s LSD multiple comparisons test. Glucose, insulin and c-peptide responses were evaluated using two-way ANOVA on repeated measures followed by Sidak’s multiple comparisons test. ANCOVA was performed to assess the effect of E2 on heat production in mice fed LFD or HFD, with body weight as covariate, after verifying the homogeneity of the regression slopes (interactions between the covariate and the effects were non-significant). The resulting adjusted values of heat production were further analyzed using two-way ANOVA followed by Uncorrected Fisher’s LSD multiple comparisons.

### Mini meta-analysis

The experimental design was similar between rats and mice; thus, a mini meta-analysis was conducted following an established method for within-paper meta-analyses (29). The aim was to evaluate the overall impact of diet, OVX and treatment, on body composition (body weight, fat and lean mass), blood parameters (blood glucose and insulin levels and HOMA-IR) and glucose and insulin responses (AUC) during GTT. The effect size (Cohen’s d) was calculated for each comparison, then converted into Pearson’s correlation to find the significance of the effect. Stouffer’s Z test was used to test whether the effects were significant after combining data from both species (i.e., the generality of the effect). To test whether the effects were different across species, the Z-test for independent correlations was used (after converting correlations using Fisher’s z transform).

## Results

### Estradiol treatment decreased body weight and fat mass in ovariectomized LFD and HFD animals

Body composition was assessed by DXA in intact mice and rats after ∼12 weeks of HFD feeding. In both species, HFD-fed animals exhibited significantly higher body weight and an increased fat mass compared to LFD-fed animals (Fig. 2). Around eight weeks after OVX (corresponding to ∼20 weeks total of HFD feeding), body composition was evaluated in VEH or E2 treated animals. In LFD-VEH rats, OVX increased body weight and fat mass compared to intact LFD rats (Fig. 2). Interestingly, OVX had no effect on body weight and body composition in HFD rats. On the other hand, body weight and fat mass was significantly lower in E2 treated rats compared to VEH treated rats, regardless of the diet (Fig. 2). Moreover, E2 treated rats had a lower body weight and fat mass compared to intact rats who were fed the same diet. No effect of diet, OVX or treatment was observed on lean mass in rats.

**Figure 2:**
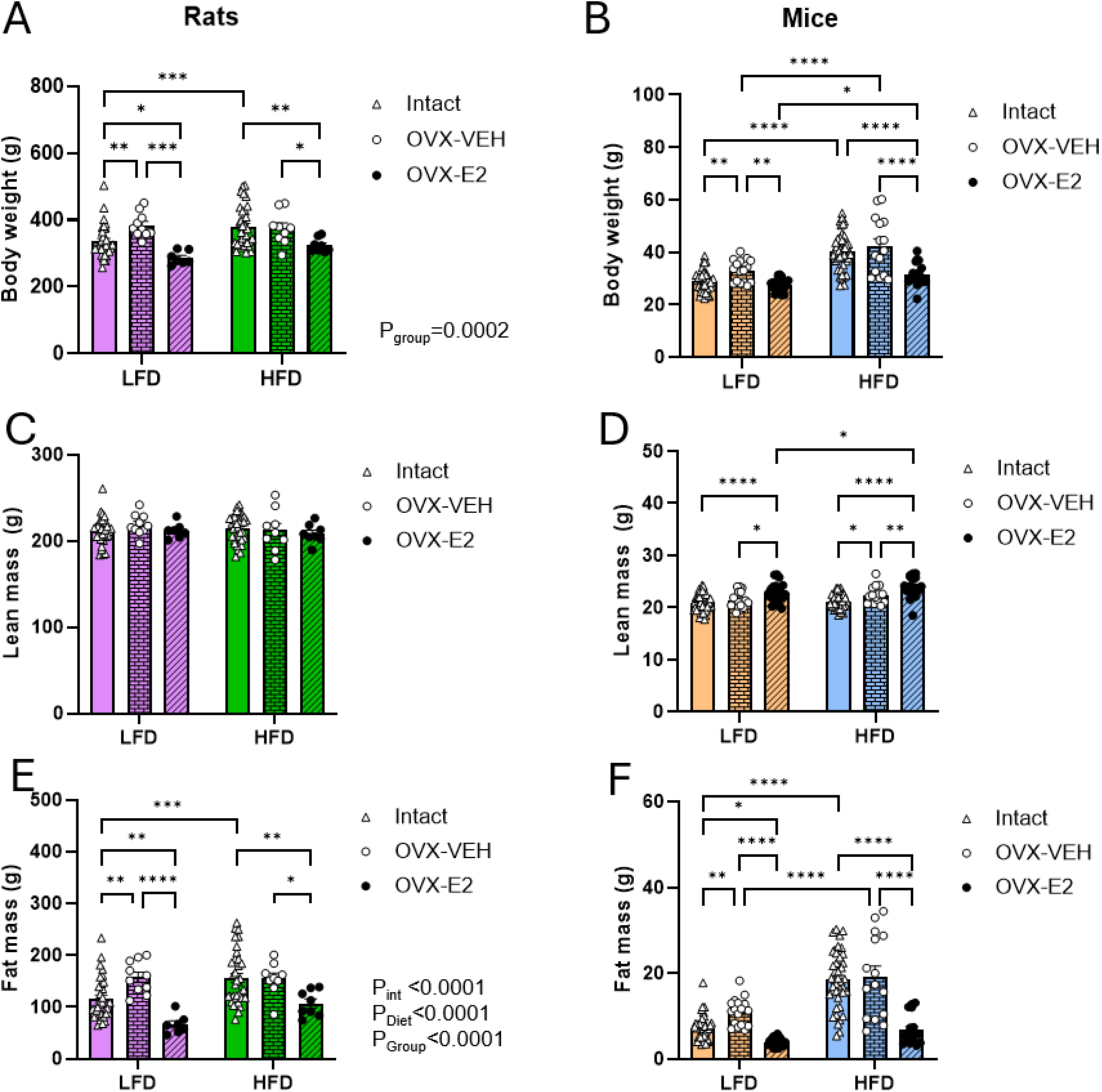
Estradiol treatment has beneficial impact on body composition in LFD and HFD animals. Body composition was assessed by DXA in lightly anesthetized animals, including **(A-B)** body weight, **(C-D)** lean mass, and **(E-F)** fat mass in rats (**A-C-E**, n=33-34 intact, 12 months old, n=7-10 OVX-LFD, n=8-9 OVX-HFD, 14 months old) and in mice (**B-D-F**, n=43-44 intact, 12 months old, n=17-22 OVX-LFD, n=15-17 OVX-HFD, 14 months old). Data are represented as mean ± SEM. The effects of diet and group were analyzed by Two-way ANOVA followed by Uncorrected Fisher’s LSD multiple comparisons test (* P<0.05, ** P<0.01, *** P<0.001, **** P<0.0001). Significant ANOVA result: (A) Group: F (2, 94) = 9.613; P=0.0002; (B) Diet x Group: F (2, 152) = 5.811; P=0.0037; Diet: F (1, 152) = 68.34; P<0.0001; Group: F (2, 152) = 19.00; P<0.0001; (D) Diet: F (1, 152) = 27.949; P=0.0055; Group: F (1, 152) = 26.45; P<0.0001; (E) Diet: F (1, 94) = 6.478; P=0.0126; Group: F (2, 94) = 12.29; P<0.0001; (F) Diet x Group: F (2, 152) = 9.629; P<0.0001; Diet: F (1, 152) = 72.92; P<0.0001; Group: F (2, 152) = 40.20; P<0.0001.

Similarly to rats, OVX increased body weight and fat mass in LFD-VEH mice compared to intact LFD mice, but not in HFD-VEH mice compared to intact HFD mice. However, a slight increase in lean mass was observed in HFD-VEH mice (Fig.2). E2 treatment prevented OVX-induced weight gain, increased lean mass and decreased fat mass in LFD mice. Furthermore, E2 treatment induced weight loss in HFD-fed mice, increased lean mass and drastically decreased fat mass compared to intact HFD mice (Fig. 2).

### Estradiol treatment had a beneficial impact on basal glucose homeostasis in LFD and HFD animals

Basal blood glucose and insulin levels were determined after a 5-hour food restriction from blood collected from the tail vein at the start of the glucose tolerance test. In rats, 12 weeks of HFD increased basal blood glucose level compared to intact LFD rats, whereas no change in blood insulin levels and in the Homeostatic Model Assessment of Insulin Resistance (HOMA-IR) index were observed (Fig.3). Surprisingly, OVX had no effect on blood glucose and insulin levels in LFD rats. In HFD rats, blood glucose and insulin levels showed a decreasing trend; these changes were sufficient to significantly lower the index of HOMA-IR (Fig.3). E2 treated rats had a lower blood glucose level compared to VEH treated rats with no changes observed in blood insulin and HOMA-IR. In addition, E2 treatment contributed to lower blood glucose, blood insulin and HOMA-IR compared to intact rats, regardless of the diet (Fig.3).

**Figure 3:**
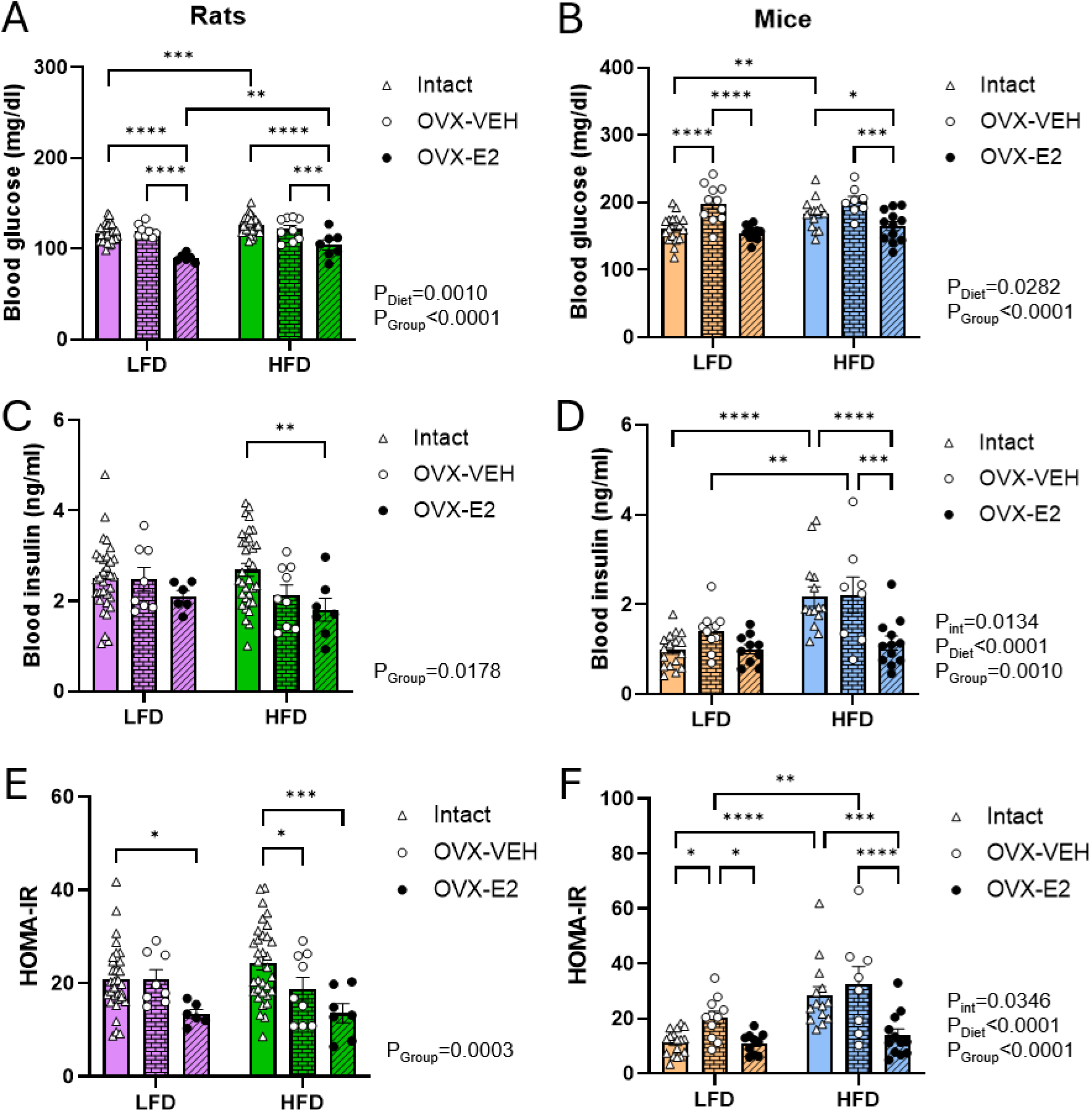
Estradiol treatment has beneficial impact on basal glucose homeostasis in LFD and HFD animals. (A-B) Basal blood glucose and **(C-D)** insulin levels were measured after a 5-hour food restriction from blood collected from the tail vein of rats and mice at the start of GTT (T0). **(E-F)** HOMA-IR was calculated as follows: (GlcT0 (mmol/L) x InsT0 (μU/ml))/22.5. Data are represented as mean ± SEM in rats **(A-C-E**, n=33-34 intact, 12 months old, n=6-8 OVX-LFD, n=7-9 OVX-HFD, 14 months old) and in mice (**B-D-F**, n=17-14 intact, 12 months old, n=10-11 OVX-LFD, n=8-12 OVX-HFD, 14 months old). The effects of diet and group were analyzed by Two-way ANOVA followed by Uncorrected Fisher’s LSD multiple comparisons test (* P<0.05, ** P<0.01, *** P<0.001, **** P<0.0001). Significant ANOVA result: (A) Diet: F (1, 89) = 11.66; P=0.0010; Group: F (2, 89) = 34.97; P<0.0001; (B) Diet: F (1, 66) = 5.034; P=0.0282; Group: F (2, 66) = 18.11; P<0.0001; (C) Group: F (2, 89) = 4.218; P=0.0178; (D) Diet x Group: F(2, 66) = 4.605; P=0.0134; Diet: F (1, 66) = 21.99; P<0.0001; Group: F (2, 66) = 7.703; P=0.0010; (E) Group: F (2, 89) = 8.734; P=0.0003; (F) Diet x Group: F(2, 66) = 3.542; P=0.0346; Diet: F (1, 66) = 21.20; P<0.0001; Group: F (2, 66) = 10.74; P<0.0001.

In mice, HFD increased basal blood glucose and insulin levels compared to intact LFD mice, leading to an elevated HOMA-IR (Fig.3). OVX increased blood glucose and HOMA-IR in LFD-VEH mice whereas no changes were observed in HFD-VEH mice compared to diet matched intact mice. Interestingly, E2 treatment prevented OVX-induced changes in blood glucose and HOMA-IR in LFD mice and decreased blood glucose, blood insulin and HOMA-IR in HFD mice (Fig.3).

### Estradiol treatment reduced glucose-induced insulin secretion and lowered insulin sensitivity

Glucose tolerance test (GTT) performed in intact HFD-fed rats (2g of glucose per kg of body weight) resulted in higher blood glucose level and increased area under the glucose curve (AUC) compared to intact LFD-fed rats, with no significant differences in insulin secretion (Fig.4A-B). Similarly, in intact HFD-fed mice, higher blood glucose values and increased AUC glucose were observed compared to intact LFD-fed mice, as well as higher insulin levels but no differences in insulin secretion (Fig.4C-D). As the difference in body weight between lean and obese animals might have a confounding effect, GTT in response to 2g of glucose per kg of lean mass was performed on an additional group of mice (Supp Fig. 1A-B). No differences were found in blood glucose and insulin values and their corresponding AUC between intact LFD and HFD mice, suggesting that the higher dose of glucose injected in the obese animals may have contributed to the elevated AUC glucose observed (Fig.4A, C). However, higher glucose levels in HFD animals failed to trigger a higher insulin secretion (Fig.4B, D) suggesting that HFD animals have altered glucose-induced insulin secretion.

**Figure 4:**
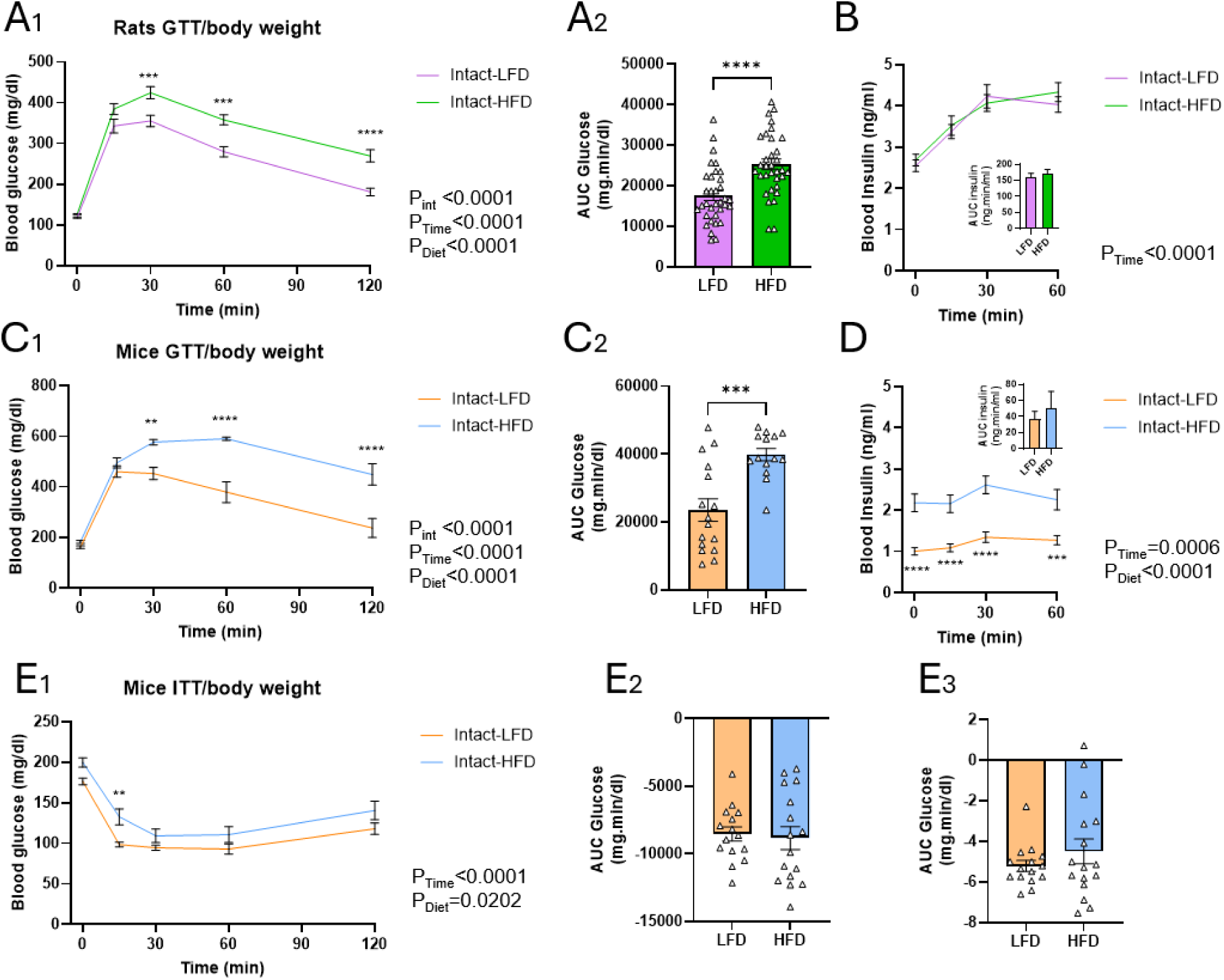
Twelve weeks of HFD induced glucose intolerance in intact mice and rats. Glucose tolerance tests (GTT) were performed following a 5-hour food restriction. A solution of 20-30% D-glucose was injected intraperitoneally (IP, 2g/kg of body weight) and blood glucose levels were monitored for 2h. **(A)** Blood glucose levels **(A1)** and area under the glucose curve **(A2)** in intact rats (n=33-34). **(B)** Plasma insulin levels **(B1)** and area under the insulin curve **(B2)** in intact rats (n=33-34). **(C)** Blood glucose levels **(C1)** and area under the glucose curve **(C2)** in intact mice (n=14-16). **(D)** Plasma insulin levels **(D1)** and area under the insulin curve **(D2)** in intact mice (n=14-16). Insulin tolerance tests (ITT) were performed following a 2-hour food restriction. Insulin was injected intraperitoneally (IP, 0.75 U/kg of body weight). **(E)** Blood glucose levels **(E1)**, area under the glucose curve **(E2)** and initial glucose response to insulin injection (slope 0-15min, **E3**) in intact mice (n=15-16). Data are represented as mean ± SEM. Differences between LFD and HFD animals in glucose and insulin curves were analyzed by Two-way ANOVA on repeated measures followed by Sidak’s multiple comparisons test (* P<0.05, ** P<0.01, *** P<0.001, **** P<0.0001). Significant ANOVA result: (A) Time x Diet: F(4, 260) = 6.536; P<0.0001; Time: F(4, 260) = 304.9; P<0.0001; Diet: F(1, 65) = 17.90; P<0.0001; (B) Time: F(3, 192) = 77.23; P<0.0001; (C) Time x Diet: F(4, 112) = 9.208; P<0.0001; Time: F(4, 112) = 88.94; P<0.0001; Diet: F(1, 28) = 21.60; P<0.0001; (D) Time: F(3, 84) = 6.399; P=0.0006; Diet: F(1, 28) = 29.64; P<0.0001; (E) Time: F(4, 116) = 128.0; P<0.0001; Diet: F(1, 29) = 6.042; P=0.0202. Differences between LFD and HFD animals in glucose and insulin AUC and insulin slope were analyzed by t-test (*** P<0.001, **** P<0.0001).

To further investigate whether HFD mice developed insulin resistance, insulin tolerance test (ITT) was conducted following IP injection of 0.75U insulin per kg of body weight (Fig. 4E). Although glucose values were slightly higher in HFD mice compared to LFD mice, no difference was observed in the overall response (AUC) or in the initial glucose response to insulin injection (slope 0-15min), between intact LFD and HFD mice. Interestingly, when the insulin dose was adjusted to lean mass, HFD-fed mice exhibited a significantly higher blood glucose during the 2h test whereas the overall response (AUC) was not different between the groups (Supp Fig. 1C). Furthermore, insulin was less efficient in lowering blood glucose in HFD mice during the first 15min, indicating a lower sensitivity to insulin in HFD mice compared to LFD mice.

In ovariectomized rats, HFD subjects exhibited higher AUC glucose than LFD subjects, regardless of their treatment (Fig.5A). LFD-E2 and LFD-VEH had similar glucose responses while LFD-E2 rats had a drastically reduced insulin response compared to LFD-VEH rats. No differences were observed in AUC insulin between HFD-E2 and HFD-VEH rats (Fig.5B). Circulating insulin levels do not directly reflect insulin secretion as the liver rapidly degrades insulin, therefore, we also quantified plasma C-peptide levels during GTT as a reliable marker of beta-cell secretory function. Interestingly, C-peptide levels were decreased in E2 treated rats compared to VEH treated rats, regardless of their diet, suggesting that E2 treatment lowered glucose-induced insulin secretion (Fig.5C).

**Figure 5:**
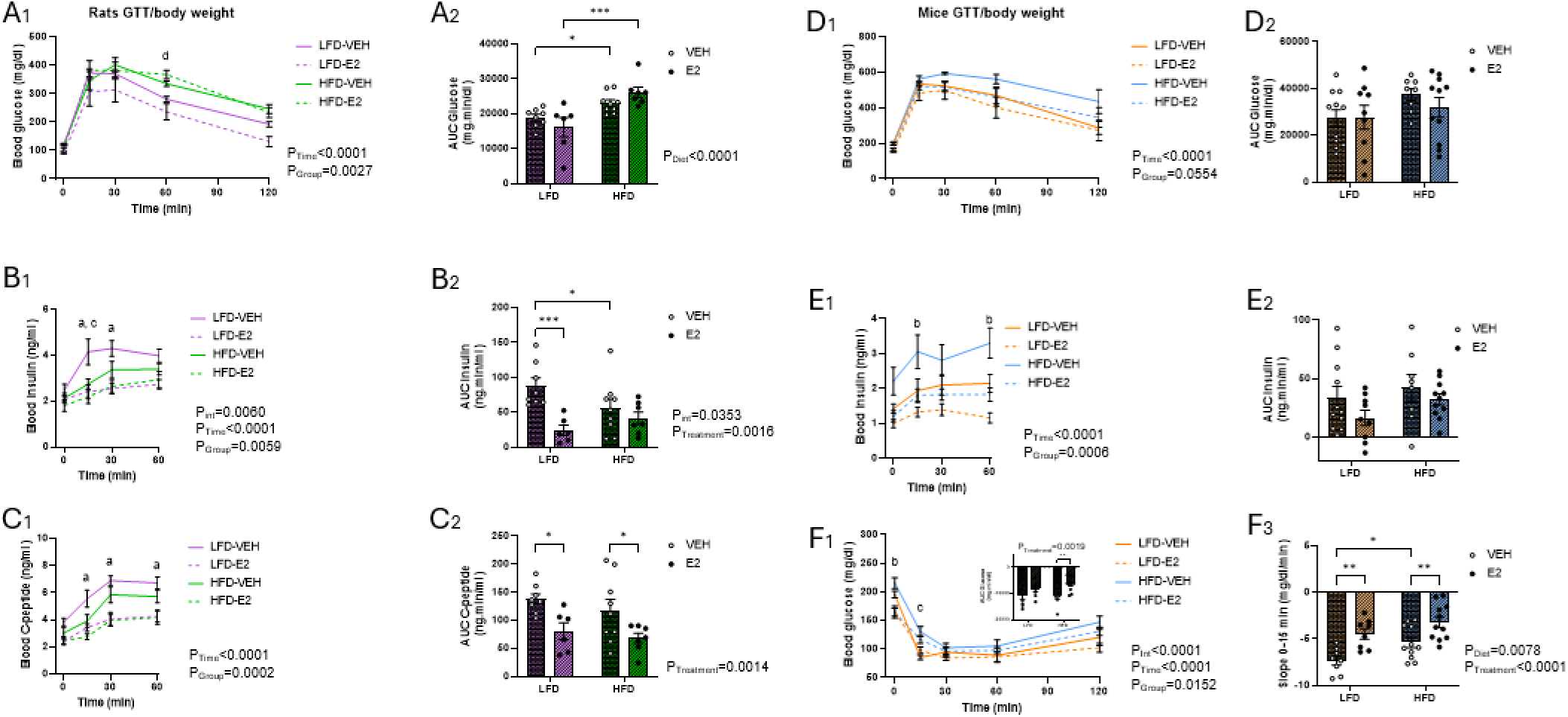
Glucose-induced insulin secretion is decreased following estradiol treatment. **(A)** Blood glucose levels and area under the glucose curve (AUC glucose) **(A1-A2)** in OVX rats (n=6-8 LFD, n=7-9 HFD) during GTT. **(B)** Plasma insulin levels and AUC insulin **(B1-B2)** in OVX rats (n=6-8 LFD, n=7-9 HFD). **(C)** Plasma C-peptide levels and AUC C-peptide **(C1-C2)** in OVX rats (n=6-8 LFD, n=7-9 HFD). **(D)** Blood glucose levels and AUC glucose **(D1-D2)** in OVX mice (n=9-11 LFD, n=8-11 HFD). **(E)** Plasma insulin levels and AUC insulin **(E1-E2)** in OVX mice (n=9-11 LFD, n=8-11 HFD). **(F)** Blood glucose levels, AUC glucose and initial glucose response to insulin (slope 0-15min) **(F1-F3)** in OVX mice (n=9-11 LFD, n=8-11 HFD) during ITT. Data are represented as mean ± SEM. Group differences were analyzed by Two-way ANOVA, repeated measures, Sidak’s test. Letters indicate differences between treated groups fed the same diet (a) LFD-VEH vs. LFD-E2 and (b) HFD-VEH vs. HFD-E2, and between diet groups receiving same treatment (c) LFD-VEH vs. HFD-VEH and (d) LFD-E2 vs. HFD-E2. Diet and treatment effects (AUCs and insulin slope) were analyzed by Two-way ANOVA, Uncorrected Fisher’s LSD (* P<0.05, ** P<0.01, *** P<0.001). Significant result: (A1) Time: F(4, 104)=134.9; P<0.0001; Group: F(3, 26)=6.129; P=0.0027; (A2) Diet: F(1, 26)=21.68; P<0.0001; (B1) Time x Group: F(9, 78)=2.841; P=0.0060; Time: F(3, 78)=31.70; P<0.0001; Group: F(3, 26)=5.221; P=0.0059; (B2) Diet x Treatment: F(1, 26)=4.930; P=0.0353; Treatment: F(1, 26)=12.34; P=0.0016; (C1) Time: F(3, 78)=51.90; P<0.0001; Group: F(3, 26)=9.459; P=0.0002; (C2) Treatment: F(1, 26)=12.86; P=0.0014; (D1) Time: F(4, 140)=93,62; P<0.0001; Group: F(3, 35)=2.781; P=0.0554; (D1) Time: F(4, 140)=93,62; P<0.0001; Group: F(3, 35)=2.781; P=0.0554; (E1) Time: F(3, 105)=21.61; P<0.0001; Group: F(3, 35)=7.273; P=0.0006; (F1) Time x Group: F(12, 124)=3.908; P<0.0001; Time: F(4, 124)=157.1; P<0.0001; Group: F(3, 31)=4.061; P=0.0152; (F2) Treatment: F(1, 31)=11.55; P=0.0019; (F3) Diet: F(1,34)=7.997; P=0.0078; Treatment: F(1, 34)=20.18; P<0.0001.

In ovariectomized mice, no significant difference was observed during GTT in glucose or insulin responses, regardless of their diet or treatment (Fig.5D-E) if the dose of glucose was adjusted to body weight. When the glucose dose was adjusted to lean mass, LFD-E2 mice had lower blood glucose values compared to LFD-VEH and a significantly lower AUC glucose compared to HFD-E2 mice. Interestingly, HFD-E2 had lower blood insulin compared to HFD-VEH, but no differences were observed in the insulin response (Supp Fig. 2A-B). Insulin tolerance test conducted in ovariectomized mice demonstrated a lower glucose response in HFD-E2 mice compared to HFD-VEH mice whereas no difference was observed between LFD-VEH and LFD-E2 mice (Fig.5F). In contrast, analysis of the initial glucose response to insulin injection (slope 0-15 min) showed that HFD-VEH were less sensitive to insulin than LFD-VEH, and E2 treated mice showed a lower sensitivity to insulin compared to diet-matched VEH animals (Fig.5F). When insulin dose was adjusted to lean mass, AUC glucose was similar between the four groups; however, insulin was less efficient in lowering blood glucose in LFD-E2 compared to LFD-VEH. Moreover, LFD-VEH exhibited higher blood glucose values compared to LFD-E2 mice 60 min and 120 min after insulin injection showing a slower recovery to basal blood glucose in LFD-E2 mice (Supp Fig. 2C). No significant differences were observed between HFD-VEH and HFD-E2 mice, or between LFD and HFD mice receiving the same treatment.

### Estradiol treatment increased energy expenditure in mice

To further assess the effect of estradiol treatment in lean and obese mice, the animals were placed in metabolic cages to examine respiratory exchange ratio (RER), locomotor activity and heat production. As expected, RER decreased in HFD-fed mice compared to LFD-fed mice, reflecting the high lipid content in the high-fat diet (Fig.6A). In addition, we observed an increased RER in HFD mice after ovariectomy whereas E2 had no effects regardless of the diet (Fig.6A). Locomotor activity was reduced after OVX, regardless of the diet. Interestingly, E2 treatment prevented OVX-induced decrease in locomotor activity in HFD mice, but not in LFD mice (Fig.6B). We then examined the daily heat production adjusted to body weight using ANCOVA analysis to evaluate the effect of diet and treatment on relative energy expenditure in mice. In LFD-fed subjects, E2 treatment significantly increased heat production compared to intact and VEH treated mice (Fig.6C) whereas in HFD-fed mice, OVX animals had a higher heat production compared to intact mice with no significant effect of E2 treatment.

**Figure 6:**
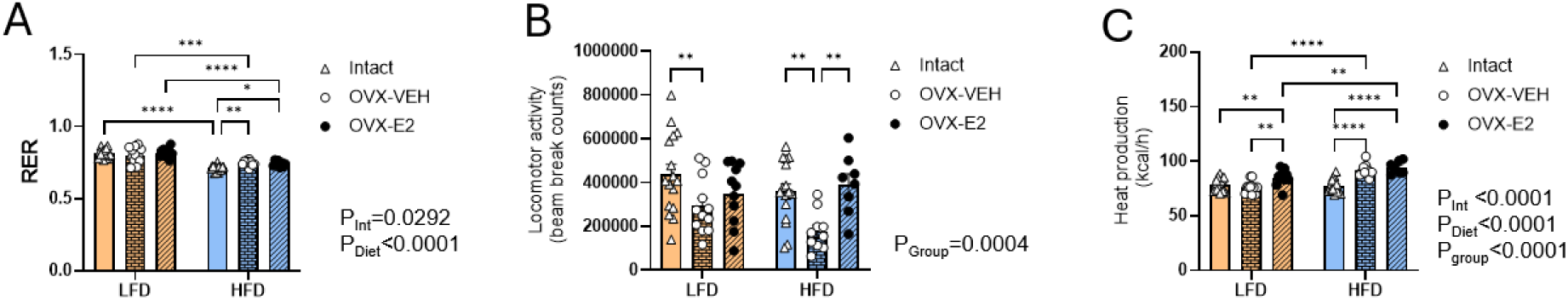
Estradiol treatment increases energy expenditure in mice. Indirect calorimetry was evaluated in mice using TSE Phenomaster metabolic chambers (TSE Systems). Respiratory exchange ratio (RER, **A**), locomotor activity **(B)** and heat production **(C)** were analyzed in mice (n=16 intact, n=11-12 LFD, n=8-11 HFD). Data are represented as mean ± SEM. The effects of diet and group were analyzed by Two-way ANOVA followed by Uncorrected Fisher’s LSD multiple comparisons test (* P<0.05, ** P<0.01, *** P<0.001, **** P<0.0001). Significant ANOVA result: (A) Diet x Group: F(2,67) = 3.725; P=0.0292; Diet: F(1, 67) = 103.1; P<0.0001; (B) Group: F(2,67) = 8.928; P=0.0004; (C) Diet x Group: F(2,64) = 11.40; P<0.0001; Diet: F(1, 64) = 28.65; P<0.0001; Group: F(2,64) = 20.78; P<0.0001.

### Expression of insulin receptors and glucose transporters in the liver

The liver plays a major role in the maintenance of proper glucose homeostasis; therefore, the effect of E2 treatment was evaluated on the liver. In rats, E2 treatment significantly increased the mRNA expression of estrogen receptor α (ERα) regardless of the diet (Fig.7A). Insulin receptor β (IRβ) was increased in LFD-E2 compared to LFD-VEH, as well as in HFD-VEH compared to LFD-VEH. There were no effects of E2 treatment on the expression levels of IRβ in rats fed the HFD (Fig.7B). The expression of GLUT-1 was not affected by the diet or treatment (Fig.7C), whereas the expression of GLUT-2 was increased in LFD-E2 compared to LFD-VEH, and in HFD-fed rats compared to LFD-fed rats, regardless of the treatment, but no significant effect of E2 was observed in HFD-fed rats (Fig.7D). In mice, E2 treatment significantly increased ERα expression in the liver of LFD-fed mice whereas the increase was not significant in HFD-fed mice (Fig.7E). In contrast to rats, no effects of diet or treatment were observed on the expression of IRβ (Fig.7F) in the liver of mice; however, GLUT-1 was significantly increased in E2 treated mice regardless of the diet (Fig.7G). In addition, there were no effects of treatment on the hepatic expression of GLUT-2, however, HFD-E2 mice had a significantly higher expression of GLUT-2 compared to LFD-E2 mice (Fig.7H).

**Figure 7:**
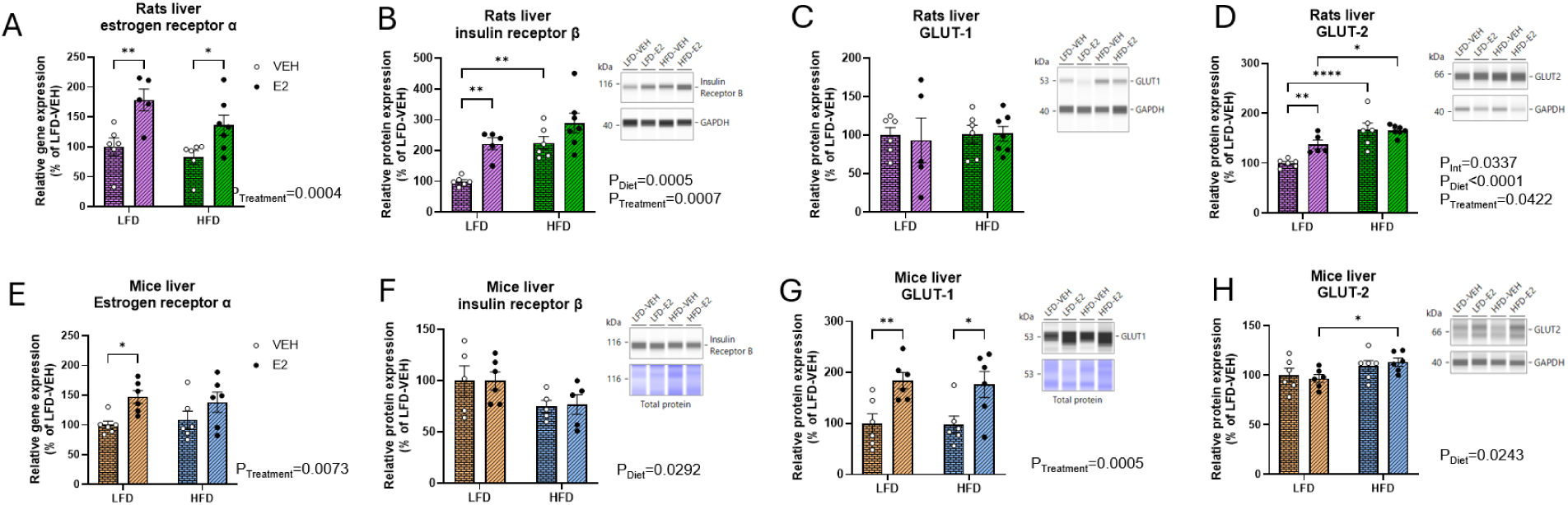
Estradiol increased insulin sensitivity in LFD rats and non-insulin Mediated Glucose Uptake in LFD mice. Analysis of estrogen receptor α expression was performed by RT-ddPCR on liver homogenates from OVX rats (**A**, n= 5-7 per group) and from OVX mice (**E**, n=5-6 per group). Semi-quantitative analysis of insulin receptor β **(B-F)**, glucose transporter 1 **(C-G)** and glucose transporter 2 **(D-H)** were performed by simple western on liver homogenates from OVX rats (**B-D,** n= 5-7 per group) and from OVX mice (**F-H**, n=5-6 per group). Representative bands are presentive next to each graph. Relative protein and gene expression are represented as mean ± SEM, as a percentage of the LFD-VEH data. The effects of diet and treatment were analyzed by Two-way ANOVA followed by Uncorrected Fisher’s LSD multiple comparisons test (* P<0.05, ** P<0.01, *** P<0.001, **** P<0.0001). Significant ANOVA result: (A) Treatment: F(1, 20) = 17.95; P=0.0004; (B) Diet: F(1, 20) = 16.97; P=0.0005; Treatment: F(1, 20) = 15.95; P=0.0007; (D) Diet x Treatment: F(1,20) = 5.197; P=0.0337; Diet: F(1, 20) = 30.79; P<0.0001; Treatment: F(1, 20) = 4.711; P=0.0422; (E) Treatment: F(1, 20) = 8.907; P=0.0073; (F) Diet: F(1, 17) = 5.675; P=0.0292; (G) Treatment: F(1, 20) = 17.01; P=0.0005; (H) Diet: F(1, 20) = 5.937; P=0.0243.

### Mini meta-analysis

A mini meta-analysis was performed comparing rats and mice as they followed a similar experimental design. The effect size (Cohen’s d) was calculated for each comparison, according to the method published by Goh and colleagues (29). Note that a negative “d” value indicates that the first group listed averaged a lower standard deviation value by a factor d compared to the second listed group. (e.g., Table 1: the body weight of intact LFD rats averaged -0.84 standard deviations lower than the body weight of intact HFD rats). The Z-test for independent correlations was used to test whether the effects were different across species. In addition, we used the Stouffer’s Z test to find the overall significance of the effects of estradiol treatment in lean and obese animals (29). P values for the test of the difference and the Stouffer’s Z test are presented in tables 1 to 9.

**Table 1:** Meta-analysis: Intact LFD vs. intact HFD.

|  |  | RATS |  |  | MICE |  |  | Test of the difference P value |  | Meta-analysis |  |
|  |  | d | P value |  | d | P value |  |  |  | Stouffer’s P value |  |
|---|---|---|---|---|---|---|---|---|---|---|---|
| Intact LFD vs intact HFD | Body weight | -0.84 | 0.0015 | ** | -2.14 | 0.0000 | **** | 0.0017 | ** | 0.0000 | **** |
|  | Fat mass | -0.95 | 0.0004 | *** | -2.38 | 0.0000 | **** | 0.0009 | *** | 0.0000 | **** |
|  | Lean mass | -0.17 | 0.4995 |  | -0.15 | 0.4758 |  | 0.9707 |  | 0.3262 |  |
|  | Blood glucose | -0.83 | 0.0017 | ** | -1.02 | 0.0120 | * | 0.7195 |  | 0.0001 | **** |
|  | Blood insulin | -0.23 | 0.3503 |  | -1.97 | 0.0001 | **** | 0.0010 | *** | 0.0006 | *** |
|  | HOMA-IR | -0.45 | 0.0795 |  | -1.93 | 0.0001 | *** | 0.0055 | ** | 0.0001 | **** |
|  | GTT AUC glucose | -1.12 | 0.0001 | **** | -1.53 | 0.0009 | *** | 0.4603 |  | 0.0000 | **** |
|  | GTT AUC insulin | -0.15 | 0.5497 |  | -0.22 | 0.5462 |  | 0.8727 |  | 0.3955 |  |

Comparison of the effect of 12 weeks of HFD on the metabolic phenotype of middle-aged rats and mice are shown in Table 1. Significant weight gain related to an increased fat mass in both animal models was observed; however, mice developed a more severe obese phenotype compared to rats. Basal blood glucose and AUC glucose during GTT were elevated in HFD animals, indicating impaired glucose tolerance. Blood insulin levels and HOMA-IR were significantly increased in mice but not in rats, suggesting that mice developed insulin resistance. Altogether, this set of data indicates that in our study, HFD mice were significantly more affected by the hypercaloric diet compared to HFD rats.

Evaluations of the effect of OVX on lean and obese animals are shown in Table 2 and 3. As expected, after OVX we observed a significant weight gain and increased fat mass in lean rats and mice. In addition, mice, but not rats, developed insulin resistance as assessed by the increased blood glucose and insulin levels as well as elevated HOMA-IR. Overall, OVX induced insulin resistance in lean animals; however, our study indicates that the metabolic phenotype of LFD mice was significantly more impacted by OVX compared to LFD rats. Interestingly, OVX had no significant effects on the metabolic phenotype of HFD rats, whereas a significant increased lean mass was observed in HFD mice after OVX. Overall, OVX had no significant impact on the metabolic conditions of obese animals.

**Table 2:** Meta-analysis: Intact LFD vs. LFD-OVX-VEH.

|  |  | RATS |  |  | MICE |  |  | Test of the difference P value |  | Meta-analysis |  |
|  |  | d | P value |  | d | P value |  |  |  | Stouffer’s P value |  |
|---|---|---|---|---|---|---|---|---|---|---|---|
| Intact LFD vs LFD-OVX-VEH | Body weight | -1.03 | 0.0088 | ** | -1.21 | 0.0002 | *** | 0.6287 |  | 0.0000 | **** |
|  | Fat mass | -1.09 | 0.0060 | ** | -1.58 | 0.0000 | **** | 0.2931 |  | 0.0000 | **** |
|  | Lean mass | -0.44 | 0.2339 |  | -0.32 | 0.2738 |  | 0.8411 |  | 0.1062 |  |
|  | Blood glucose | -0.16 | 0.6758 |  | -1.60 | 0.0011 | ** | 0.0107 | * | 0.0093 | ** |
|  | Blood insulin | 0.02 | 0.9659 |  | -1.08 | 0.0134 | * | 0.0474 | * | 0.0858 |  |
|  | HOMA-IR | -0.02 | 0.9679 |  | -1.52 | 0.0016 | ** | 0.0087 | ** | 0.0241 | * |
|  | GTT AUC glucose | -0.26 | 0.5165 |  | -0.30 | 0.4497 |  | 0.8680 |  | 0.3206 |  |
|  | GTT AUC insulin | -0.08 | 0.8409 |  | -0.97 | 0.0249 | * | 0.0987 |  | 0.0840 |  |

The combined effect of OVX and estradiol treatment in lean and obese animals are shown in Table 4 and 5. In OVX-LFD-E2 rats, total body weight, fat mass, blood glucose, HOMA-IR and glucose-induced insulin secretion were decreased compared to intact LFD rats. In mice, we only observed a reduction of fat mass and increased lean mass, suggesting that E2 treatment prevented OVX-induced weight gain and insulin resistance. Overall, E2 treatment at the time of OVX led to lower blood glucose and lower glucose-induced insulin secretion in LFD subjects, suggesting that E2 treatment increased insulin sensitivity in lean animals. Interestingly, E2 treatment had beneficial effects on the metabolic phenotype of HFD-fed animals, showing a significant decrease in total body weight, fat mass, blood glucose and insulin levels and HOMA-IR. This set of data indicates that the metabolic impairment induced by HFD did not interfere with the beneficial effect of E2 on energy metabolism.

**Table 3:**
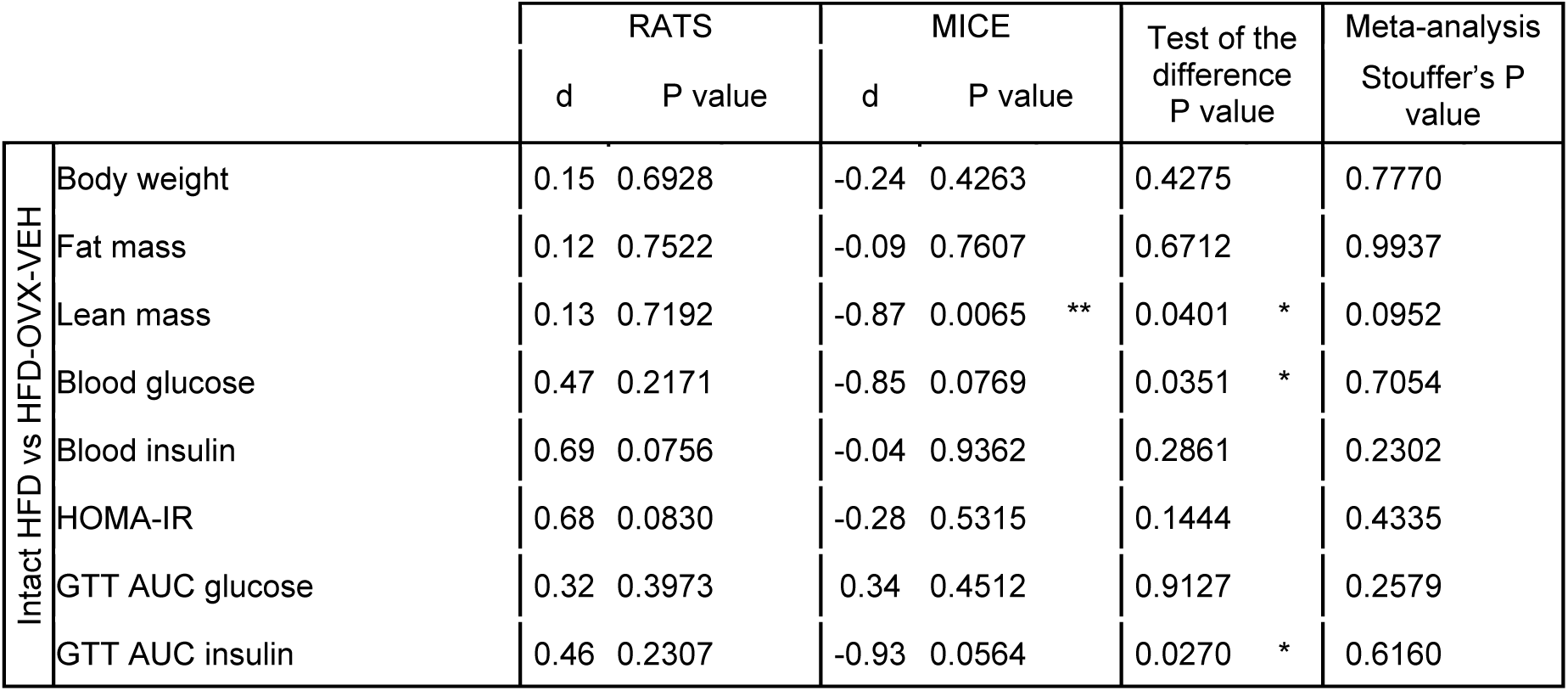
Meta-analysis: Intact HFD vs. HFD-OVX-VEH.

**Table 4:** Meta-analysis: Intact LFD vs. LFD-OVX-E2.

|  |  | RATS |  |  | MICE |  |  | Test of the difference P value |  | Meta-analysis |  |
|  |  | d | P value |  | d | P value |  |  |  | Stouffer’s P value |  |
|---|---|---|---|---|---|---|---|---|---|---|---|
| Intact LFD vs LFD-OVX-E2 | Body weight | 1.07 | 0.0175 | * | 0.34 | 0.1994 |  | 0.2587 |  | 0.0097 | ** |
|  | Fat mass | 1.30 | 0.0050 | ** | 1.55 | 0.0000 | **** | 0.3295 |  | 0.0000 | **** |
|  | Lean mass | 0.02 | 0.9608 |  | -1.08 | 0.0002 | *** | 0.0162 | * | 0.0104 | * |
|  | Blood glucose | 2.75 | 0.0000 | **** | 0.36 | 0.3688 |  | 0.0081 | ** | 0.0002 | *** |
|  | Blood insulin | 0.54 | 0.2310 |  | -0.06 | 0.8781 |  | 0.3931 |  | 0.4603 |  |
|  | HOMA-IR | 1.10 | 0.0218 | * | 0.07 | 0.8665 |  | 0.1763 |  | 0.0818 |  |
|  | GTT AUC glucose | 0.19 | 0.6754 |  | -0.30 | 0.4819 |  | 0.4411 |  | 0.8405 |  |
|  | GTT AUC insulin | 1.24 | 0.0106 | * | 0.11 | 0.7894 |  | 0.1591 |  | 0.0460 | * |

Consistent with these observations, Table 6 and 7 show that overall, E2-treated animals had lower total body weight, fat mass, blood glucose and insulin levels and HOMA-IR compared to VEH-treated animals, regardless of the diet, an effect that was comparable across species. Interestingly, there were minimal differences between LFD- and HFD-fed animals following OVX in VEH-treated groups (Table 8), except for impaired glucose tolerance observed in HFD-fed animals. OVX had no effect on the metabolic phenotype of HFD-VEH animals (table 3) suggesting that in the absence of E2 treatment, ovariectomized animals exhibit similar degrees of metabolic alterations regardless of the diet consumed before OVX. On the other hand, although we observed that E2 treatment at the time of OVX had positive effects on the metabolic phenotype of HFD-fed animals (Table 5), the type of diet consumed before OVX influences the metabolic outcomes of E2 treated animals (Table 9). Indeed, HFD-E2 animals have a higher body weight, fat mass and basal blood glucose levels compared to LFD-E2 subjects, accompanied by a lower glucose tolerance.

**Table 5:** Meta-analysis: Intact HFD vs. HFD-OVX-E2.

|  |  | RATS |  |  | MICE |  |  | Test of the difference P value |  | Meta-analysis |  |
|  |  | d | P value |  | d | P value |  |  |  | Stouffer’s P value |  |
|---|---|---|---|---|---|---|---|---|---|---|---|
| Intact HFD vs HFD-OVX-E2 | Body weight | 1.02 | 0.0160 | * | 1.40 | 0.0000 | **** | 0.3275 |  | 0.0000 | **** |
|  | Fat mass | 1.08 | 0.0111 | * | 2.02 | 0.0000 | **** | 0.0545 |  | 0.0000 | **** |
|  | Lean mass | 0.40 | 0.3121 |  | -1.74 | 0.0000 | **** | 0.0000 | **** | 0.0072 | ** |
|  | Blood glucose | 2.17 | 0.0001 | *** | 0.78 | 0.0636 |  | 0.1616 |  | 0.0000 | **** |
|  | Blood insulin | 1.10 | 0.0148 | * | 1.49 | 0.0024 | ** | 0.2899 |  | 0.0001 | *** |
|  | HOMA-IR | 1.37 | 0.0034 | ** | 1.38 | 0.0038 | ** | 0.5902 |  | 0.0000 | **** |
|  | GTT AUC glucose | -0.12 | 0.7667 |  | 0.76 | 0.0767 |  | 0.1214 |  | 0.2974 |  |
|  | GTT AUC insulin | 0.57 | 0.1819 |  | -0.69 | 0.1068 |  | 0.0415 | * | 0.8442 |  |

**Table 6:** Meta-analysis: LFD-OVX-VEH vs. LFD-OVX-E2.

|  |  | RATS |  |  | MICE |  |  | Test of the difference P value |  | Meta-analysis |  |
|  |  | d | P value |  | d | P value |  |  |  | Stouffer’s P value |  |
|---|---|---|---|---|---|---|---|---|---|---|---|
| LFD-OVX-VEH vs LFD-OVX-E2 | Body weight | 3.14 | 0.0005 | *** | 1.74 | 0.0000 | **** | 0.1642 |  | 0.0000 | **** |
|  | Fat mass | 3.40 | 0.0004 | *** | 3.19 | 0.0000 | **** | 0.8785 |  | 0.0000 | **** |
|  | Lean mass | 0.61 | 0.2340 |  | -0.77 | 0.0266 | * | 0.0339 | * | 0.4677 |  |
|  | Blood glucose | 4.81 | 0.0006 | *** | 2.07 | 0.0010 | *** | 0.0686 |  | 0.0000 | **** |
|  | Blood insulin | 0.65 | 0.2514 |  | 1.05 | 0.0329 | * | 0.6242 |  | 0.0204 | * |
|  | HOMA-IR | 1.68 | 0.0167 | * | 1.52 | 0.0056 | ** | 0.8819 |  | 0.0003 | *** |
|  | GTT AUC glucose | 0.56 | 0.3138 |  | -0.03 | 0.9520 |  | 0.4544 |  | 0.5031 |  |
|  | GTT AUC insulin | 2.61 | 0.0031 | ** | 1.04 | 0.0394 | * | 0.1362 |  | 0.0004 | *** |

**Table 7:** Meta-analysis: HFD-OVX-VEH vs. HFD-OVX-E2.

|  |  | RATS |  |  | MICE |  |  | Test of the difference P value | Meta-analysis |  |
|  |  | d | P value |  | d | P value |  |  | Stouffer’s P value |  |
|---|---|---|---|---|---|---|---|---|---|---|
| HFD-OVX-VEH vs HFD-OVX-E2 | Body weight | 1.31 | 0.0243 | * | 1.35 | 0.0016 | ** | 0.9590 | 0.0001 | *** |
|  | Fat mass | 1.64 | 0.0089 | ** | 1.76 | 0.0002 | *** | 0.8962 | 0.0000 | **** |
|  | Lean mass | 0.21 | 0.6647 |  | -0.80 | 0.0358 | * | 0.1281 | 0.2388 |  |
|  | Blood glucose | 1.32 | 0.0283 | * | 1.66 | 0.0048 | ** | 0.7323 | 0.0004 | *** |
|  | Blood insulin | 0.49 | 0.3463 |  | 1.31 | 0.0158 | * | 0.3233 | 0.0177 | * |
|  | HOMA-IR | 0.79 | 0.1423 |  | 1.43 | 0.0104 | * | 0.4689 | 0.0044 | ** |
|  | GTT AUC glucose | -0.92 | 0.0959 |  | 0.48 | 0.3110 |  | 0.0686 | 0.6449 |  |
|  | GTT AUC insulin | 0.10 | 0.8406 |  | 0.36 | 0.4454 |  | 0.7347 | 0.4954 |  |

**Table 8:**
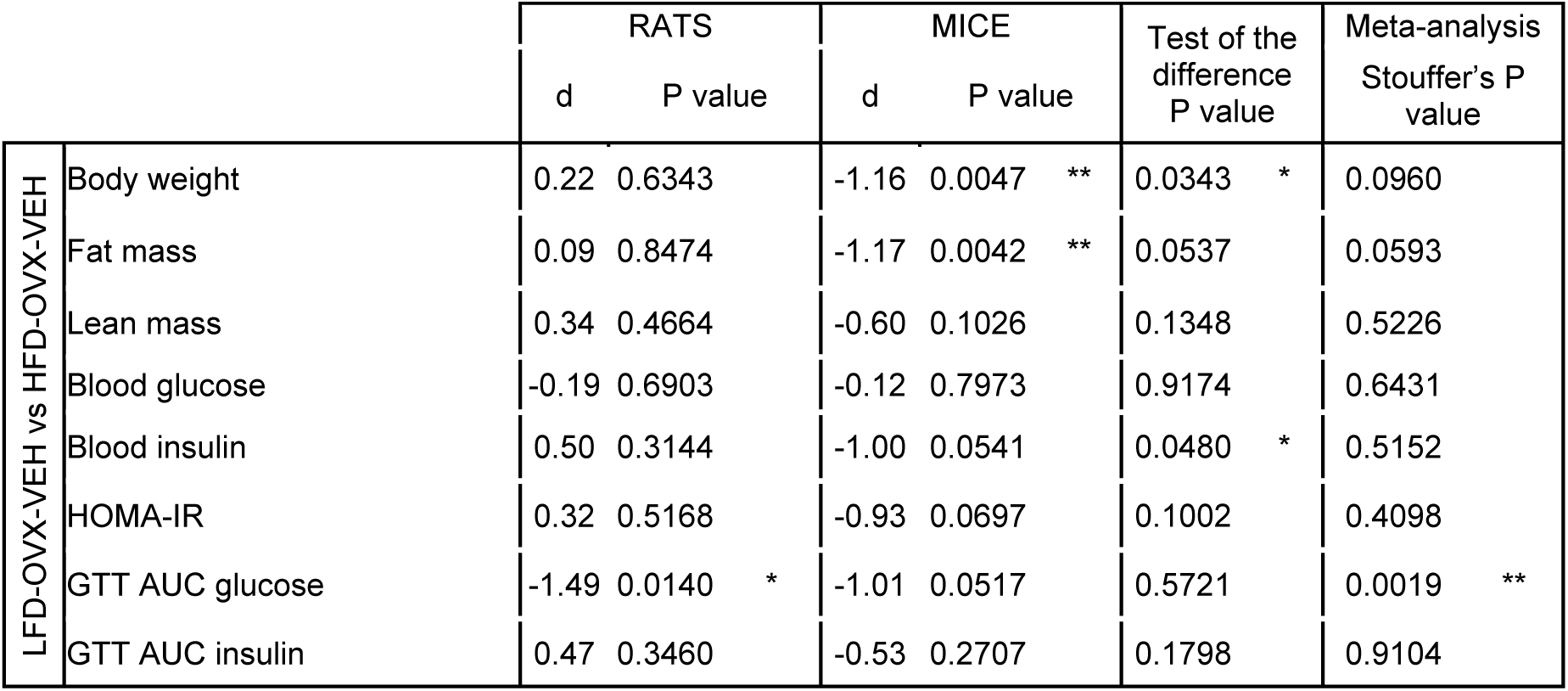
Meta-analysis: LFD-OVX-VEH vs. HFD-OVX-VEH.

|  |  | RATS |  | MICE |  | Test of the difference P value | Meta-analysis |
|  |  | d | P value | d | P value |  | Stouffer’s P value |
|---|---|---|---|---|---|---|---|
| LFD-OVX-VEH vs HFD-OVX-VEH | Body weight | 0.22 | 0.6343 | -1.16 | 0.0047 ** | 0.0343 * | 0.0960 |
|  | Fat mass | 0.09 | 0.8474 | -1.17 | 0.0042 ** | 0.0537 | 0.0593 |
|  | Lean mass | 0.34 | 0.4664 | -0.60 | 0.1026 | 0.1348 | 0.5226 |
|  | Blood glucose | -0.19 | 0.6903 | -0.12 | 0.7973 | 0.9174 | 0.6431 |
|  | Blood insulin | 0.50 | 0.3144 | -1.00 | 0.0541 | 0.0480 * | 0.5152 |
|  | HOMA-IR | 0.32 | 0.5168 | -0.93 | 0.0697 | 0.1002 | 0.4098 |
|  | GTT AUC glucose | -1.49 | 0.0140 * | -1.01 | 0.0517 | 0.5721 | 0.0019 ** |
|  | GTT AUC insulin | 0.47 | 0.3460 | -0.53 | 0.2707 | 0.1798 | 0.9104 |

**Table 9:** Meta-analysis: LFD-OVX-E2 vs. HFD-OVX-E2.

|  |  | RATS |  |  | MICE |  |  | Test of the difference P value | Meta-analysis |  |
|  |  | d | P value |  | d | P value |  |  | Stouffer’s P value |  |
|---|---|---|---|---|---|---|---|---|---|---|
| LFD-OVX-E2 vs HFD-OVX-E2 | Body weight | -1.84 | 0.0088 | ** | -1.20 | 0.0014 | ** | 0.4435 | 0.0000 | **** |
|  | Fat mass | -1.83 | 0.0090 | ** | -1.20 | 0.0014 | ** | 0.4466 | 0.0000 | **** |
|  | Lean mass | 0.34 | 0.5119 |  | -0.60 | 0.0740 |  | 0.1627 | 0.4239 |  |
|  | Blood glucose | -1.31 | 0.0486 | * | -0.57 | 0.2005 |  | 0.3925 | 0.0215 | * |
|  | Blood insulin | 0.55 | 0.3407 |  | -0.30 | 0.4849 |  | 0.2815 | 0.8573 |  |
|  | HOMA-IR | -0.03 | 0.9565 |  | -0.44 | 0.3189 |  | 0.6075 | 0.4572 |  |
|  | GTT AUC glucose | -1.84 | 0.0147 | * | -0.29 | 0.5165 |  | 0.0893 | 0.0289 | * |
|  | GTT AUC insulin | -1.44 | 0.0352 | * | -1.51 | 0.0072 | ** | 0.9493 | 0.0007 | *** |

## Discussion

Menopause caused decrease in circulating ovarian hormones has been associated with an increased incidence of metabolic disorders (30) as well as an increased risks of cognitive decline in women (1). Preclinical studies in healthy animal models of menopause demonstrated that hormonal treatments prevent alteration of energy metabolism and support cognitive functions (2, 31); however, reports from clinical studies are inconsistent and strongly suggest that the metabolic health of women impacts the outcomes of hormone therapy (4). In the present study, we investigated the effect of estradiol treatment on energy metabolism in middle-aged, ovariectomized mice and rats with pre-existing metabolic disorders, which in our opinion, is a closer representation of women participating in clinical trials.

The use of hypercaloric diets, including our HFD, is a common practice to model and investigate human metabolic disorders (8, 32, 33). In general, induction of metabolic disorders in female rodents require a longer exposure to obesogenic diets compared to males. Maric and colleagues showed that 10 weeks of HFD was not sufficient to increase the body weight of young female Sprague-Dawley rats compared to chow fed control, whereas differences in body weight gain were observed after 2 weeks of HFD in males (34). Similarly, young male C57BL/6N mice gained significantly more weight during the 10 weeks of HFD compared to females, even though female mice on HFD had a significantly higher body weight than chow fed female mice (34). Their study showed that mice responded to the metabolic challenge with a more severe metabolic phenotype than rats, consistent with the findings of our meta-analysis. In contrast to the observations in young rodents, we found that in middle-aged rats and mice, 12 weeks of HFD was sufficient to induce significant weight gain and fat accumulation. The time difference required to develop obesity is likely due to the age of the animals at the start of the diet (10 weeks vs. 9.5 months) and it further supports the concept that the susceptibility to diet-induced obesity is increased with age in female rodents.

The link between the loss of estrogens observed with menopause and the development of obesity and metabolic disorders has been well documented (11, 35). Consistently, our findings show that LFD-fed animals developed obesity after OVX compared to intact subjects. In addition, mice developed insulin resistance demonstrated by the elevated blood glucose and HOMA-IR. On the other hand, very little is known regarding the effect of loss of estrogens in obese subjects. Interestingly, in obese HFD-fed animals removal of the ovaries did not result in additional weight gain and worsening of insulin resistance. In postmenopausal women, studies showed that aromatase activity, the enzyme responsible for the conversion of androgens to estrogens, in many tissues including the adipose tissue, is positively correlated with body weight and increases with age (36, 37). These findings suggest that the adipose tissue becomes a major source of estrogens after menopause, especially in obese subjects. In our study, middle-aged HFD-fed animals had higher fat mass than LFD-fed animals, and it is possible that this excess adipose tissue somewhat lessened the effect of OVX on the loss of estrogens and thus on the metabolic outcome of HFD-fed animals; however, further detailed studies are needed to investigate this scenario.

We found that E2 treatment in middle-aged ovariectomized LFD fed animals was beneficial to prevent OVX-induced weight gain and the impairment of glucose homeostasis, whereas E2 treatment in HFD-fed animals led to weight loss accompanied by a large decrease in fat mass, as well as a significant improvement in glucose metabolism. These findings are consistent with previous studies using young animals demonstrating that E2 treatment is beneficial to improve body composition and energy metabolism in rodents fed with an obesogenic diet (9, 22, 23, 38, 39, 40). The precise mechanisms by which estradiol improves body composition and energy metabolism remain unclear, although several underlying mechanisms are being explored.

Bless and colleagues demonstrated that estradiol treatment increased hypothalamic neurogenesis in OVX mice kept on a standard chow diet (41). Notably, a subset of these newly generated neurons expressed ERα and were responsive to leptin, suggesting a role in modulating food intake (42). Interestingly, hypothalamic neurogenesis was not affected by estradiol treatment in animals fed a high-fat diet, suggesting that weight loss observed in HFD-E2 animals results from a different mechanism. Indeed, a recent study from Buttler and colleagues showed that estradiol treatment started at the same time as HFD prevented HFD-induced hypothalamic microgliosis, participating in reducing caloric intake and weight gain in HFD-E2 rats (43). On the other hand, Yokota-Nakagi and colleagues showed that E2 treatment after OVX decreased energy intake and weight gain by inhibiting the orexigenic action of ghrelin, regardless of the metabolic status (44). Furthermore, our previous findings revealed that E2 treatment prevented the HFD-induced overactivity of liver-related neurons in the hypothalamus that may contribute to the improved metabolic status observed in HFD-E2 mice (25). These findings indicate that estradiol exerts important central actions that contribute to reduced food intake and improved metabolic regulation. In summary, our data demonstrates that E2 treatment is beneficial regardless of the metabolic status; however, different mechanisms seem to be involved in LFD- and HFD-fed animals.

Ovariectomized mice are more susceptible to the development of obesity due to a decrease in energy expenditure and an increase in adipose tissue inflammation associated with larger adipocytes (45). In addition, previous studies showed that estradiol protects females from obesity via an inhibitory effect on the expression of adipogenic genes, promoting fatty acids oxidation over triglyceride storage in the adipose tissue (9, 46). Estradiol also participates in lowering inflammation in white adipose tissue (WAT) by increasing the expression of anti-inflammatory genes and decreasing pro-inflammatory genes and thus contributing to enhanced insulin sensitivity (47). In the liver, E2 participates in decreasing the expression of lipogenic genes resulting in a reduction of hepatic triglyceride content (38). Moreover, E2 exerts antidiabetogenic effects through suppression of the expression of hepatic Glucose-6-phosphatase and upregulation of GLUT2 expression in the liver (38, 48). In addition to preventing lipid accumulation, E2 treatment supports the maintenance of energy expenditure in multiple ways. For instance, estradiol treatment, via the activation of ERα, prevents OVX-induced dysregulation of circadian rhythms, maintaining daily energy expenditure and eating behavior (49, 50, 51). Consistently, our *in vivo* findings demonstrated that OVX induced a drastic reduction in locomotor activity in middle-aged LFD- and HFD-fed mice. Interestingly, estradiol treatment prevented OVX-induced reduction in energy expenditure by maintaining locomotor activity, especially in HFD-fed mice, and increased heat production in LFD-fed mice. In the muscle, a deficiency in estrogens decreased the ability for contraction-stimulated glucose uptake in rats and estradiol treatment enhanced the oxidative capacity of muscle tissues, participating in normalizing blood glucose levels (46, 52). In healthy animals, estradiol induce an increased expression and translocation of insulin-depending glucose transporter 4 (GLUT4) in the muscle and activate insulin signaling pathway by increasing the phosphorylation of PI3K/AKT pathway (48). Altogether, these studies are consistent with our in vivo findings demonstrating that E2 treatment prevented weight gain in LFD-fed mice and it is highly likely that reduced fat mass in E2-treated HFD-fed mice is due to one of the above-mentioned mechanisms; however, further studies are needed to distinguish the precise underlying mechanisms.

A consensus in the literature is that estradiol participates in preventing the development of insulin resistance in healthy animals and improves insulin sensitivity in HFD animals (10, 53, 54). Specifically, E2 treated animals display lower blood glucose levels and improved HOMA-IR compared to control animals, which is consistent with our findings. On the other hand, the effect of E2 treatment on glucose-stimulated insulin secretion or insulin-stimulated glucose clearance has not been investigated. In rats, our data show that glucose-stimulated insulin secretion was drastically decreased in E2 treated animals and was confirmed by quantification of C-peptide during GTT. E2 treatment in LFD rats increased the hepatic expression of IRβ and GLUT2, but not GLUT1, which is consistent with an increased insulin sensitivity in the liver. In contrast, no difference in circulating insulin was observed between HFD-VEH and HFD-E2 rats, suggesting that estradiol treatment reduced hepatic insulin clearance. This hypothesis is consistent with the study from Santos and colleagues showing that a deficiency in estrogens led to an increased hepatic insulin clearance in OVX mice whereas estradiol treatment reduced the expression of insulin-degrading enzyme in the liver (55). Estradiol treatment had no effect on the hepatic expression of IRβ, GLUT1 and GLUT2 in HFD-fed rats suggesting that estradiol treatment modulated hepatic insulin clearance but not insulin sensitivity in obese rats. In mice, GTT per lean mass showed that LFD-E2 mice had a higher glucose clearance than the other groups and glucose-stimulated insulin secretion was lower in E2 treated mice compared to VEH treated mice, although the AUCs were not significantly different. C-peptide quantification was not performed in mice due to the low amount of blood collected during GTT; however, we performed insulin tolerance tests to evaluate insulin-stimulated glucose clearance. Our data revealed that the insulin sensitivity of E2 treated mice was not better than the VEH treated mice one. On the contrary, the initial glucose response to insulin secretion was steeper in VEH treated animals compared to E2 treated mice, regardless of their metabolic status. Protein analyses of the liver showed that E2 treatment had no effect on the hepatic expression of IRβ and GLUT2, whereas GLUT1 expression was increased in E2 treated mice, regardless of their diet. This set of data suggests that estradiol stimulated the non-insulin mediated glucose uptake (NIMGU), without altering insulin sensitivity in middle-aged mice. Estrogens can stimulate glucose uptake in tissues other than the liver. For instance, they facilitate glucose uptake via the activation of GLUT1 to protect endothelial cells from ischemia (56), increase insulin-stimulated glucose uptake in the skeletal muscle of healthy female rats (57, 58) while OVX reduces the expression of GLUT1 in the brain (59). However, the impact of HFD on the ability of estrogens to facilitate glucose uptake remains to be studied.

In conclusion, our study demonstrates that animals receiving E2 treatment have better metabolic outcomes compared to VEH treated animals within their diet group. Although, E2 treatment was beneficial to both LFD- and HFD-fed animals, it was more beneficial in LFD-fed animals because E2 prevented the apparition of metabolic disorders, whereas in HFD-fed animals, E2 only improved their metabolic outcomes. However, we have to keep in mind that the metabolic phenotype of HFD-fed rodents tended to be more impaired than LFD animals at the start of the treatment. Interestingly, our findings suggest that in rats, estradiol treatment modulates hepatic insulin clearance; whereas in mice it modulates non-insulin mediated hepatic glucose uptake without altering insulin sensitivity. Although these differential mechanisms may be species dependent, we found that mice were significantly more affected by HFD compared to rats; therefore, different stages of metabolic dysfunctions may play a role.

### Perspectives and Significance

Menopause is a major physiological transition that affects multiple organ systems, and women enter this period with highly diverse metabolic profiles. Our findings demonstrate that estradiol supplementation provides metabolic benefits regardless of the metabolic states in rodents, however, the underlying processes appear different depending on the physiological condition of the subject. In our study, we demonstrated that while estradiol primarily prevents the development of metabolic dysfunctions in healthy individuals, it mitigates the adverse consequences of an established metabolic disease. These findings have important implications because metabolic health is increasingly recognized as a key determinant of outcomes beyond peripheral tissues. In particular, obesity, insulin resistance, and diabetes are associated with an increased risk of cognitive decline and neurodegenerative disorders in postmenopausal women, suggesting that metabolic status may influence the efficacy of hormone therapy across multiple physiological systems. The species-specific differences observed in our study further highlight the complexity of translating preclinical findings to humans. Future studies should identify the mechanisms underlying the context-dependent actions of estradiol and determine how pre-existing metabolic conditions shape both metabolic and neural responses to hormone therapy, ultimately guiding the development of more effective and personalized interventions for menopausal women.

## Declarations

### Ethics approval and consent to participate

Experiments were conducted based on the guidelines of the National Institutes of Health Guide for the Care and Use of Laboratory Animals and approved by Tulane University’s Institutional Animal Care and Use Committee. Animal protocol ID #1490 and #2291 (mice); #1491 and #2299 (rats).

## Consent for publication

Not applicable

## Availability of data and materials

The datasets used and analyzed during the current study are available from the corresponding author on reasonable request.

## Competing interests

The authors declare that they have no competing interests.

## Funding

The work was supported by NIH P01AG071746.

## Authors’ contributions

Conceptualization: LDD, MJM, JMD, AZ

Data curation: LDD, MJM, CMD, ABW, SK, AFD, RKD, JBR

Formal analysis: LDD, MJM, CMD

Funding acquisition: JMD, AZ

Investigation: LDD, MJM, JMD, AZ

Methodology: LDD, MJM, CMD, JMD, AZ

Project administration: LDD, MJM, CMD, ABW, SK, AFD, RKD, JMD, AZ

Resources:

Software:

Supervision: LDD, MJM, JMD, AZ

Validation: LDD, CMD

Visualization: LDD, CMD, AZ

Writing – original draft: LDD, MJM, CMD, JBR, AZ

Writing – review and editing: LDD, MJM, CMD, ABW, SK, AFD, RKD, JBR, JMD, AZ

## Acknowledgements

We thank the NIH P01AG071746 Cardiometabolic Core and the Hormones and Behavior Core for their help with the surgeries and hormone treatment.

## Notes

### Competing Interest Statement

The authors have declared no competing interest.

