## Supplemental Figures 1 and 2 for "Estradiol treatment after ovariectomy differently affects middle-aged lean and diet-induced obese rats and mice"

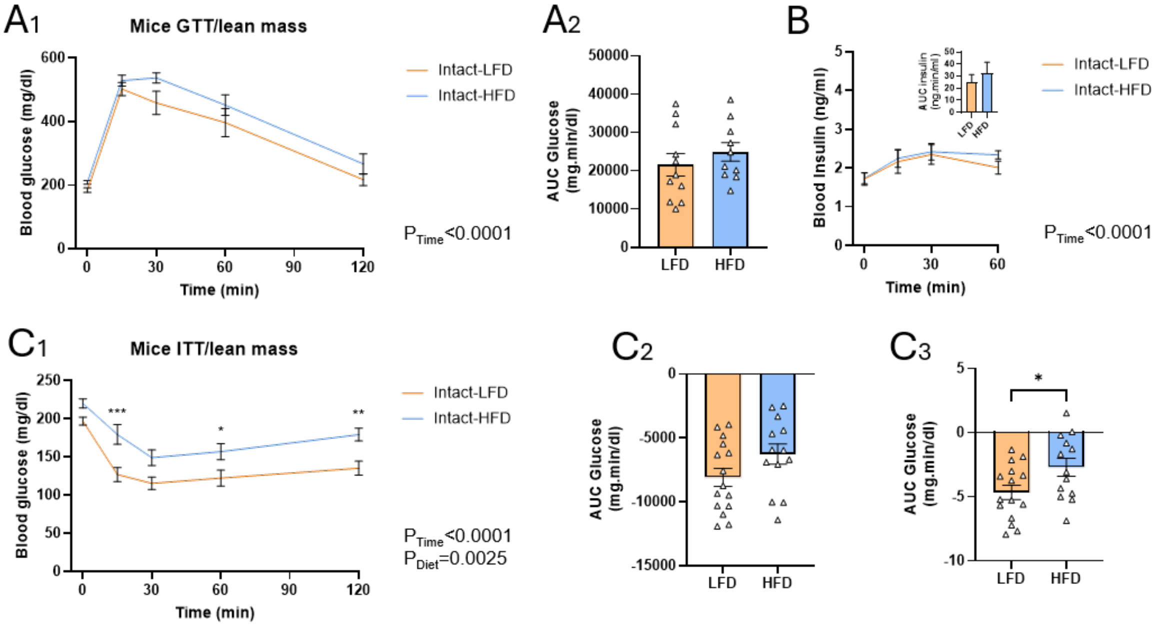


**<u>Supplementary figure 1:</u> Twelve weeks of HFD induced insulin resistance in intact mice.**

Glucose tolerance tests (GTT) were performed following a 5-hour food restriction. A solution of 20-30% D-glucose was injected intraperitoneally (IP, 2g/kg of lean mass) and blood glucose levels were monitored for 2h. **(A)** Blood glucose levels **(A1)** and area under the glucose curve **(A2)** in intact mice (n=10-11). **(B)** Plasma insulin levels **(B1)** and area under the insulin curve **(B2)** in intact mice (n=10-11). Insulin tolerance tests (ITT) were performed following a 2-hour food restriction. Insulin was injected intraperitoneally (IP, 0.75 U/kg of lean mass). **(C)** Blood glucose levels **(C1)**, area under the glucose curve **(C2)** and initial glucose response to insulin injection (slope 0-15min, **C3**) in intact mice (n=13-15). Data are represented as mean ± SEM. Differences between LFD and HFD mice in glucose and insulin curves were analyzed by Two-way ANOVA on repeated measures followed by Sidak’s multiple comparisons test (* $P<0.05$, ** $P<0.01$). Significant ANOVA result: (A) Time: $F(4, 76) = 109.9$; $P<0.0001$; (B) Time: $F(3, 57) = 11.56$; $P<0.0001$; (C) Time: $F(4, 104) = 64.06$; $P<0.0001$; Diet: $F(1,26) = 11.15$; $P=0.0025$. Differences between LFD and HFD mice in glucose and insulin AUC and insulin slope were analyzed by t-test (* $P<0.05$).

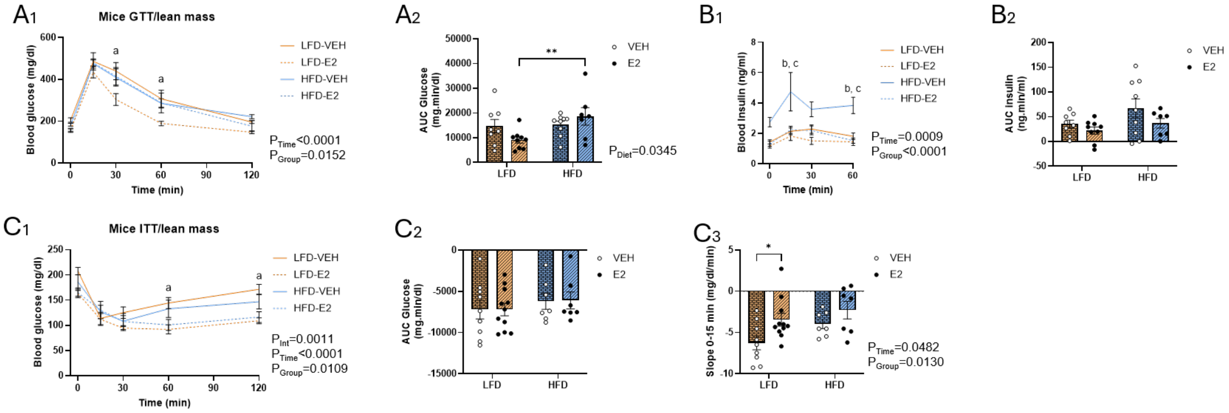


**<u>Supplementary figure 2:</u> Estradiol treatment improves glucose tolerance and decreases insulin sensitivity in LFD-fed mice.**

Glucose tolerance tests (GTT) were performed following a 5-hour food restriction. A solution of 20-30% D-glucose was injected intraperitoneally (IP, 2g/kg of lean mass) and blood glucose levels were monitored for 2h. **(A)** Blood glucose levels **(A1)** and area under the glucose curve **(A2)** in OVX mice (n=8-9 LFD, n=7-9 HFD). **(B)** Plasma insulin levels **(B1)** and area under the insulin curve **(B2)** in OVX mice (n=8-9 LFD, n=7-9 HFD). Insulin tolerance tests (ITT) were performed following a 2-hour food restriction. Insulin was injected intraperitoneally (IP, 0.75 U/kg of lean mass). **(C)** Blood glucose levels **(C1)**, area under the glucose curve **(C2)** and initial glucose response to insulin injection (slope 0-15min, **C3**) in OVX mice (n=9-11 LFD, n=7 HFD). Data are represented as mean ± SEM. Data are represented as mean ± SEM. Differences between groups in glucose and insulin curves were analyzed by Two-way ANOVA on repeated measures followed by Sidak’s multiple comparisons test. Letters were used to indicate significant differences between treated groups fed the same diet (a) LFD-VEH vs LFD-E2 and (b) HFD-VEH vs HFD-E2, and between diet groups receiving the same treatment (c) LFD-VEH vs HFD-VEH and (d) LFD-E2 vs HFD-E2. The effects of diet and treatment in glucose and insulin AUC and insulin slope were analyzed by Two-way ANOVA followed by Uncorrected Fisher's LSD multiple comparisons test

(* $P<0.05$, ** $P<0.01$). Significant ANOVA result: (A1) Time: $F(4, 116) = 141.4$; $P<0.0001$; Group: $F(3, 29) = 4.105$; $P=0.0152$; (A2) Diet: $F(1, 29) = 4.923$; $P=0.0345$; (B1) Time: $F(3, 87) = 6.043$; $P=0.0009$; Group: $F(3, 29) = 10.30$; $P<0.0001$; (C1) Time x Group: $F(12, 120) = 2.996$; $P=0.0011$; Time: $F(4, 120) = 53.95$; $P<0.0001$; Group: $F(3, 30) = 4.417$; $P=0.0109$; (C3) Diet: $F(1, 30) = 4.244$; $P=0.0482$; Treatment: $F(1, 30) = 6.975$; $P=0.0130$.
